# Longitudinal MR angiographic evaluation of experimentally induced cerebral aneurysms in rats

**DOI:** 10.64898/2026.12.08.772104

**Authors:** Sungbin Hwang, Mohamed Adel Deniwar, Kyubong Lee, Jong-Tae Yoon, Mihyeon Kim, Yeonsoo Kim, Boseong Kwon, Yunsun Song, Deok Hee Lee

**Affiliations:** Department of Radiology, Research Institute of Radiology, Asan Medical Center, University of Ulsan College of Medicine, Seoul, Republic of Korea; Biomedical Engineering Research Center, Asan Institute for Life Sciences, Asan Medical Center, Seoul, Korea; Department of Neurosurgery, Mansoura University Hospital, Mansoura, Egypt; Korea University Guro Hospital

**Keywords:** rat, animal model, cerebral aneurysm, cerebral artery, magnetic resonance angiography

## Abstract

**Background:** High-field (7-T) MR angiography (MRA) can visualize the cerebral arteries even in small experimental animals. We evaluated the feasibility of longitudinal 7-T time-of-flight (TOF) MRA for depicting morphologic change of the circle of Willis (CoW) including focal outpouchings (presumed aneurysms) in rats subjected to different aneurysm-induction protocols.

**Methods:** Thirty-eight female Sprague-Dawley rats were assigned to four groups according to the induction protocol: sham surgery with a high-salt diet (group 1, n = 2), right renal artery and left common carotid artery ligation plus a high-salt diet (group 2, n = 13), the same ligations with a regular diet and cisterna magna elastase injection after the week 4 MRI examination (group 3, n = 11), or the same ligations plus a high-salt diet containing β-aminopropionitrile (BAPN) (group 4, n = 12). Axial and coronal T2-weighted images and three-dimensional time-of-flight (TOF) MRA were acquired on a 7-T scanner at 4, 12, 20, and 34 weeks after surgery. Cerebral arterial diameters and focal outpouchings were measured on serial MRA.

**Results:** Five rats died within 4 weeks of surgery, all in group 4. Among the 31 rats in the induction groups that survived beyond week 4, 12 had at least one MRA-detectable aneurysm (38.7%). Of the 15 aneurysms, 10 (66.7%) were in the right anterior cerebral artery distal to the olfactory artery origin, and 13 (86.7%) were visible by week 12 on retrospective review. Mean aneurysm dimensions generally increased over time. Across all groups, the right anterior cerebral artery distal to the olfactory artery origin enlarged, and both middle cerebral arteries narrowed. Of the 33 rats in all four groups that survived beyond week 4, 11 (33.3%) died during follow-up through week 34.

**Conclusion:** Serial 7-T TOF MRA enabled longitudinal visualization and measurement of the CoW vascular morphology and focal arterial outpouchings (presumed aneurysms) in a rat cerebral aneurysm model.

## 1. Introduction

Rat models of cerebral aneurysm (CA) are widely used in basic and translational research to investigate disease mechanisms and evaluate potential treatments [1–7]. Among the available induction methods, the model introduced by Hashimoto et al. is widely used and combines carotid and renal artery ligation with a high-salt diet [8–12]. Modifications of this model include the use of elastase or β-aminopropionitrile (BAPN), which can weaken the arterial wall and promote aneurysm formation [11].

Research using rat CA models has largely focused on morphological changes during aneurysm development, including molecular and cellular alterations in the arterial wall at specific anatomical sites. These changes have typically been assessed by histology or by molecular, cellular, immunological, and genetic analyses of the cerebral arterial wall or aneurysm lesions [2, 3, 13–20]. Such methods provide valuable information about vascular pathology but generally require tissue collection and animal sacrifice. Consequently, they do not readily permit repeated, noninvasive assessment of the same lesion over time.

High-field magnetic resonance imaging (MRI) using animal-bore systems has been explored in previous studies [21–24]. Its application to small-animal cerebrovascular research, however, has been limited by spatial resolution that may be insufficient to depict subtle arterial lesions. Advances in small-animal MRI and image-rendering techniques have improved the visualization of small vessels. These developments may allow three-dimensional (3D) volume-rendered (VR) images of the rat cerebral arteries to be used for longitudinal assessment of arterial remodeling and aneurysm morphology.

In this preliminary study, we evaluated the feasibility of serial MRA for visualizing focal arterial outpouchings (presumed aneurysms) in rats undergoing different induction protocols. We assessed the location, earliest visibility, and dimensions of these lesions and measured longitudinal changes in arterial caliber around the circle of Willis.

## 2. Materials and Methods

### 2.1. Animals and experimental grouping

Thirty-eight female Sprague-Dawley rats (specific-pathogen-free; Jabio, Seoul, Republic of Korea), aged 8 weeks and weighing 200–210 g, were used. To explore different approaches to aneurysm induction, the animals were assigned to four groups. Group 1 (n = 2) underwent sham surgery without renal artery or common carotid artery (CCA) ligation and received a high-salt diet. Group 2 (n = 13) underwent right renal artery and left CCA ligation and received a high-salt diet. Group 3 (n = 11) underwent the same ligations, received a regular diet, and underwent elastase injection into the subarachnoid space after the 4-week MRI examination. Group 4 (n = 12) underwent the same ligations and received a diet containing both BAPN and high salt.

### 2.2. Surgical procedure

Before the main experiment, three rats were used to familiarize the investigators with rat anatomy. All experimental animals were anesthetized by intramuscular injection of tiletamine and zolazepam (50 mg/kg; Zoletil®; Virbac, Seoul, Republic of Korea) and xylazine hydrochloride (5–10 mg/kg; Rompun®; Bayer Korea, Seoul, Republic of Korea). The neck and upper chest were shaved and disinfected. For left CCA ligation, a 3-cm midline cervical incision was made from the thyroid cartilage to the upper sternum.

The sternocleidomastoid muscle was dissected laterally to expose the trachea and left CCA. The jugular vein and vagus nerve were carefully separated from the CCA, which was then ligated with 3-0 black silk suture.

For right renal artery ligation, a vertical midline incision was made in the back and the right renal artery was exposed. A tapered 32- or 33-gauge needle was positioned adjacent to the artery. The suture was tied firmly around the artery and needle, after which the needle was removed.

Group 1 underwent a midline incision without arterial ligation for sham surgery. After surgery, gentamicin (0.08 mg/kg, intraperitoneally, once daily) and an analgesic (1 mg/kg, intraperitoneally, once daily) were administered for 3 days, and the animals were monitored for their general condition. The procedures lasted approximately 1 hour in groups 2–4 and 40 minutes in group 1. In group 3, elastase was administered after the 4-week postoperative MRA examination. Following a suboccipital incision, 18 mU of elastase (E1250-50MG; Sigma-Aldrich, St. Louis, MO, USA) was injected into the subarachnoid space through the cisterna magna.

### 2.3. Housing environment and diet

The rats were housed under the same environmental conditions, with free access to water; the assigned diets differed among groups. Groups 1 and 2 received a high-salt diet containing 8% NaCl beginning 1 day after surgery. Group 3 received an unmodified regular diet. Group 4 received a diet containing 8% NaCl and 0.12% BAPN. All animals had ad libitum access to their assigned diets and were maintained at 25 ± 2 °C under a 12-h light/12-h dark cycle.

### 2.4. MRA protocol and image acquisition

For MRI, the animals were anesthetized by spontaneous inhalation of 2% isoflurane delivered through a face mask in a gas mixture of 70% N₂O and 30% O₂ at a flow rate of 1.0 L/min. Respiration was monitored, and body temperature was maintained at 37.5 ± 0.5°C using a circulating-water bath system (CW-05G Heated Circulating Water Bath; MIDSCI, St. Louis, MO, USA). Imaging was performed on a 7-T MRI system with an animal bore (Bruker BioSpin, Ettlingen, Germany). Axial and coronal T2-weighted images were acquired with an echo time (TE) of 66 ms, repetition time (TR) of 5,250 ms, flip angle of 16°, slice thickness of 1 mm, field of view (FOV) of 28 × 28 mm, and acquisition time of 2 minutes. Three-dimensional TOF images were acquired with a TE of 2 ms, TR of 12 ms, flip angle of 20°, slab thickness of 28 mm, FOV of 28 × 28 × 28 mm, and acquisition time of 12 minutes. MRI examinations were performed at 4, 12, 20, and 34 weeks after surgery. Animals that died before a scheduled examination did not undergo subsequent imaging. TOF-MRA data were reconstructed as 3D VR images using RadiAnt DICOM Viewer (Medixant, Poland).

### 2.5. Measurement of CoW arteries and focal arterial outpouchings

On both sides, we measured the internal carotid artery (ICA) proximal to the middle cerebral artery (MCA) origin, the MCA trunk, the olfactory artery (OA), and the anterior cerebral artery (ACA) proximal and distal to the OA origin (pre-OA and post-OA segments). The basilar artery (BA) was measured immediately proximal to its bifurcation. We compared arterial diameters across serial MRA examinations (Figure 1).

**Figure 1.**
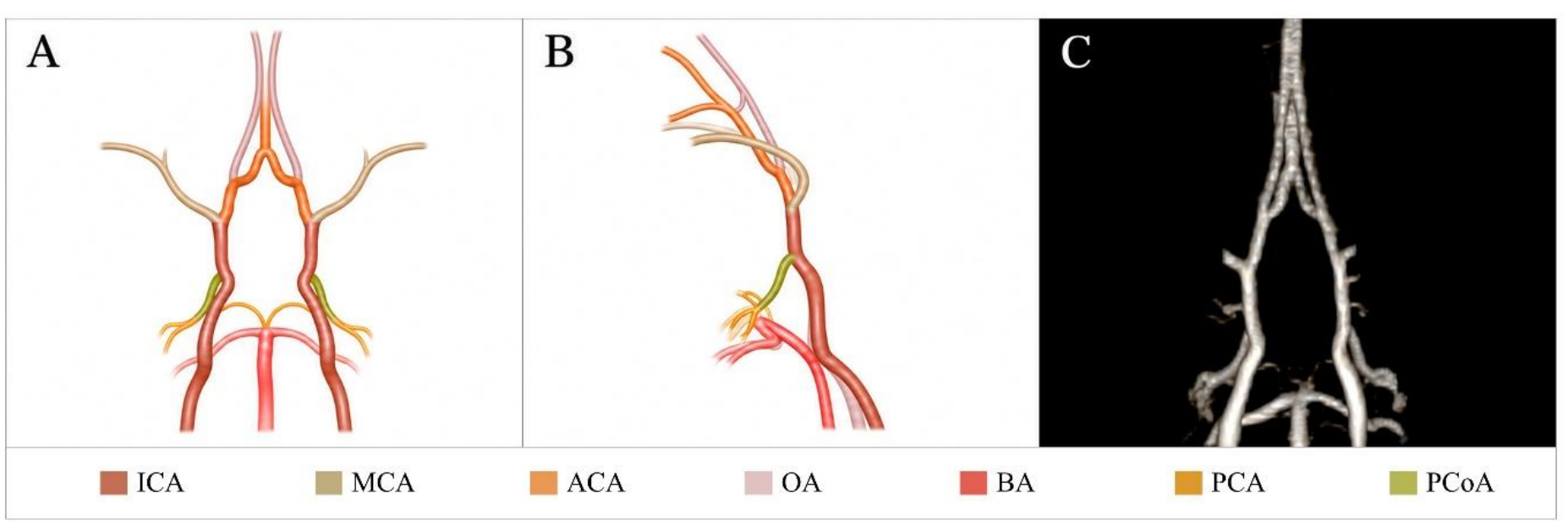
Circle of Willis anatomy. Ventral (A) and lateral (B) schematic views and a ventral TOF-MRA reconstruction (C).

We classified a focal outpouching as an aneurysm if its height exceeded 50% of the parent artery diameter or if serial MRA showed clear interval enlargement of a smaller outpouching. Both types of lesions were included in the aneurysm count and longitudinal measurements. On retrospective review of serial images, we recorded the earliest examination on which each lesion was visible.

Using the reconstructed TOF images using the standard volume rendering technique (RadiAnt; Medixant, Poland), we measured the neck, height, width, depth, and volume of the focal outpouchings. Neck width was measured in a plane parallel to the parent artery. Height was defined as the maximum distance from the neck plane to the aneurysm dome; width was the longest diameter perpendicular to the height; and depth was measured perpendicular to both height and width. Aneurysm volume was estimated using the ellipsoid formula: V = (π/6) × width × height × depth.

### 2.6. Statistical analysis

Survival beyond postoperative week 4 defined surgical success. Rats that died within 4 weeks were classified as surgical failures and excluded from subsequent analyses. For follow-up mortality, the denominator included all rats that survived beyond week 4, including sham controls. For animal-level aneurysm incidence, the denominator included only surviving rats in the three induction groups. Each affected rat was counted once for incidence. Location, earliest visibility on MRA, and dimensions were summarized by lesion.

Continuous measurements are summarized as means, with standard deviations where reported. Linear mixed-effects models were used to assess cerebral arterial diameters over time and across groups and aneurysm volume over time. For arterial diameters, overall time and group effects were evaluated when the time-by-group interaction was not significant. When the interaction was significant, measurements were analyzed separately by group. Pairwise comparisons used the designated reference week or group. All P values were two-sided, with P < 0.05 considered statistically significant. Analyses were performed using PASW Statistics version 18 (SPSS Inc.).

## 3. Results

Of the 38 rats, five animals (only in group 4) died within 4 weeks after surgery. Thus, 33 animals survived beyond 4 weeks, corresponding to a 4-week survival rate of 86.8% (33/38). These 33 animals were considered to have undergone successful surgery according to the prespecified definition. Representative cases are shown in Figures 2 and 3.

**Figure 2.**
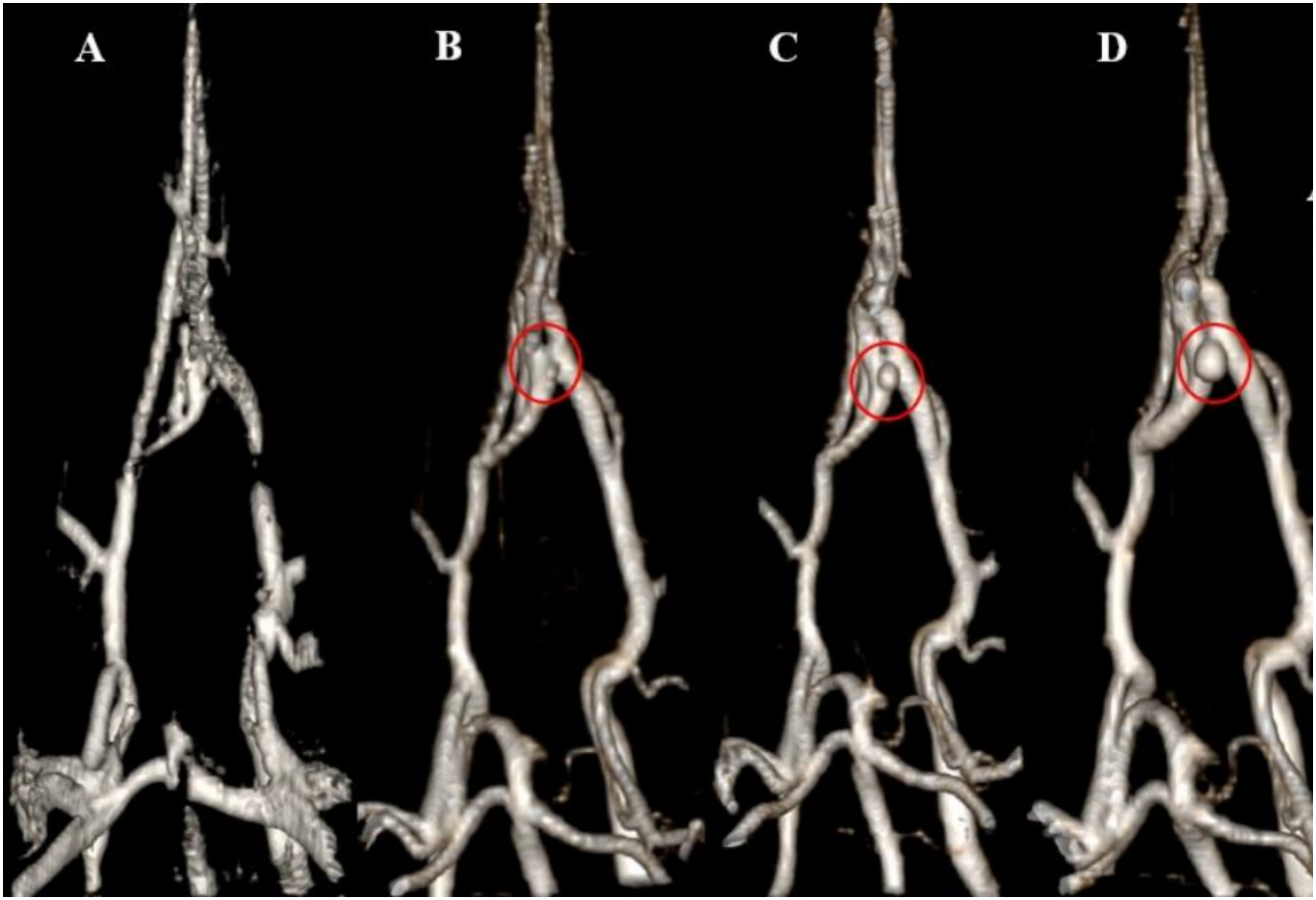
Serial MRA in group 2, rat 9. TOF-MRA at weeks 4 (A), 12 (B), 20 (C), and 34 (D). By week 20 the outpouching was more conspicuous and met the imaging criteria for an aneurysm. It had enlarged by week 34.

**Figure 3.**
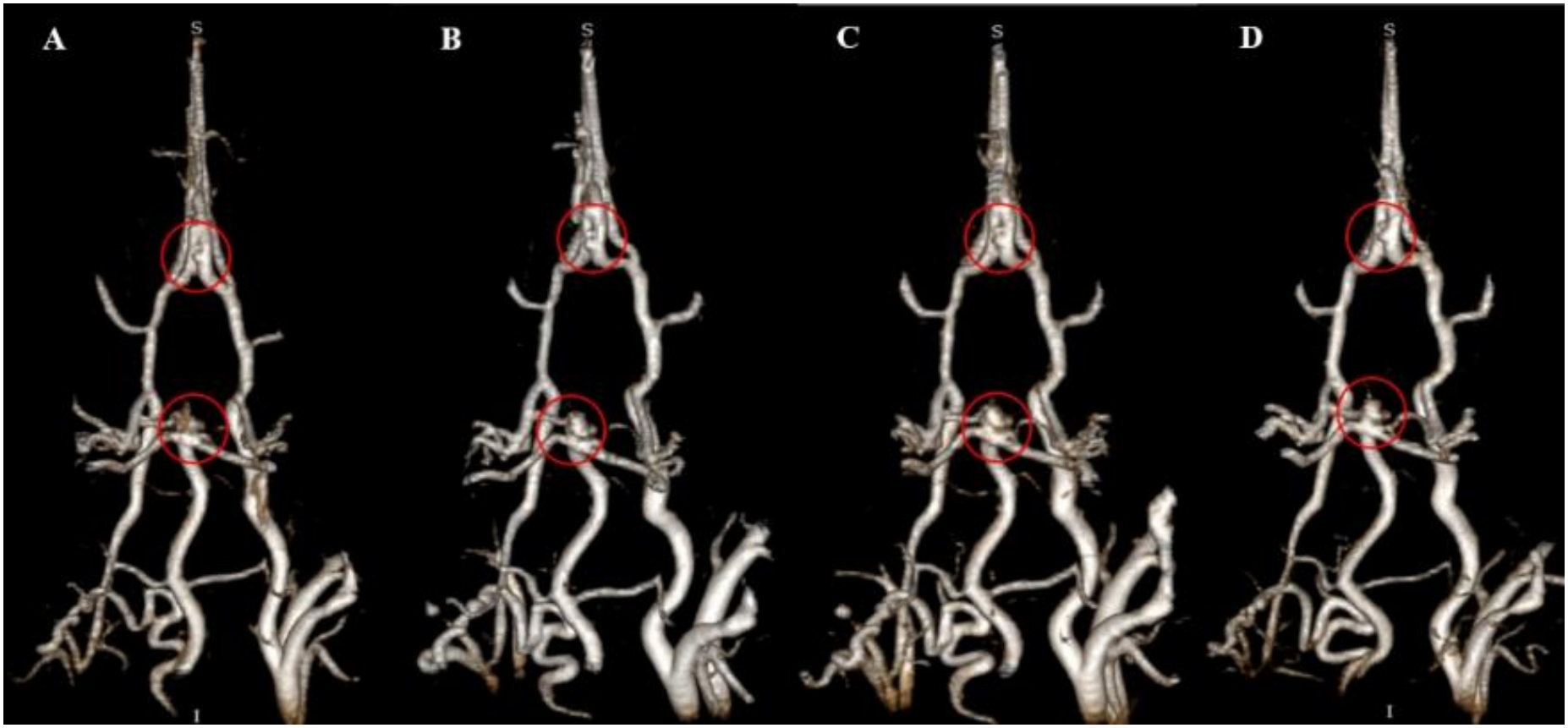
Two aneurysms in group 4, rat 27. Dorsal-view reconstructions at weeks 4 (A), 12 (B), 20 (C), and 34 (D). The two lesions were located in the right ACA distal to the OA origin and the left proximal PCA near the basilar artery.

### 3.1. Arterial changes of the CoW

The diameters of selected right-sided CoW arteries increased significantly over time, whereas the diameters of the right and left MCAs decreased significantly (P = 0.002 and P < 0.001, respectively). The left ACA pre-OA bifurcation showed a numerical decrease, although the overall time effect was not statistically significant (P = 0.056) (Figure 4; Supplementary Tables 1 and 2). For example, the diameter of the right ACA post-OA bifurcation increased from 0.36 mm at week 4 to 0.41 mm at week 20 and 0.44 mm at week 34 (P = 0.042). Mean diameters in some arterial segments were also numerically greater in group 4 than in group 2, with two segments (the left ACA pre-OA bifurcation and the left ACA post-OA bifurcation) showing statistically significant overall between-group differences (P = 0.023 and P < 0.001, respectively) (Supplementary Figure 1 and Supplementary Table 3).

**Figure 4.**
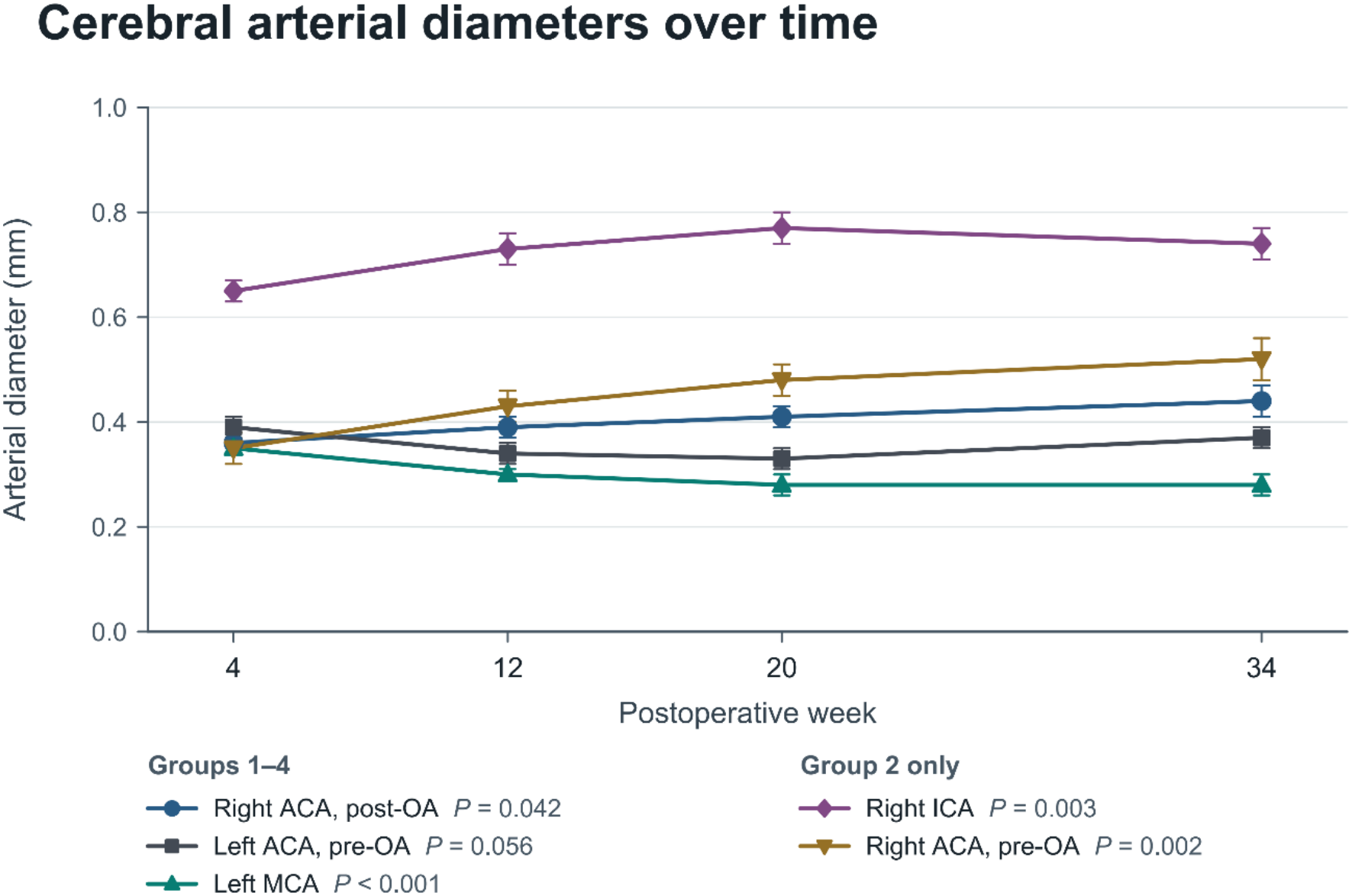
Cerebral arterial diameters on serial MRA. Across all groups, the right post-OA ACA enlarged (overall P = 0.042), and the left MCA narrowed (P < 0.001). The overall time effect for the left pre-OA ACA was P = 0.056. The right ICA and right pre-OA ACA series show group 2 only (overall P = 0.003 and P = 0.002, respectively).

### 3.2. MRA-detectable aneurysms: incidence, location, and earliest visibility

Over 34 weeks, 12 of the 31 rats in the induction groups that survived beyond week 4 had at least one MRA-detectable aneurysm (38.7%). These 12 rats had a total of 15 aneurysms (1.25 per affected rat). Neither sham control had a detectable aneurysm (Supplementary Table 4). Lesions were seen in the right ACA distal to the OA origin, the left distal ACA, the right ICA, and the P1 segment of the left posterior cerebral artery (PCA).

The most frequent location was the right ACA post-OA bifurcation, which accounted for 10 of the 15 aneurysms (66.7%) (Supplementary Table 5).

On retrospective review, 8 aneurysms were first visible at week 4, 5 at week 12, 1 at week 20, and 1 at week 34. Thus, 13 of the 15 lesions (86.7%) were visible by week 12 (Supplementary Table 6).

In group 3, six rats had seven aneurysms. Six lesions were recognized during follow-up and could then be seen retrospectively on the week 4 MRA obtained before elastase injection. The seventh lesion was first visible at week 12.

### 3.3. Aneurysm size on serial MRA

Mean aneurysm width was 0.49 mm at week 4, 0.54 mm at week 20, and 0.64 mm at week 34. Mean neck width, height, width, and depth at each examination are shown in Supplementary Figure 2. Mean aneurysm volume increased over the observation period (overall time effect, P = 0.031; Figure 5).

**Figure 5.**
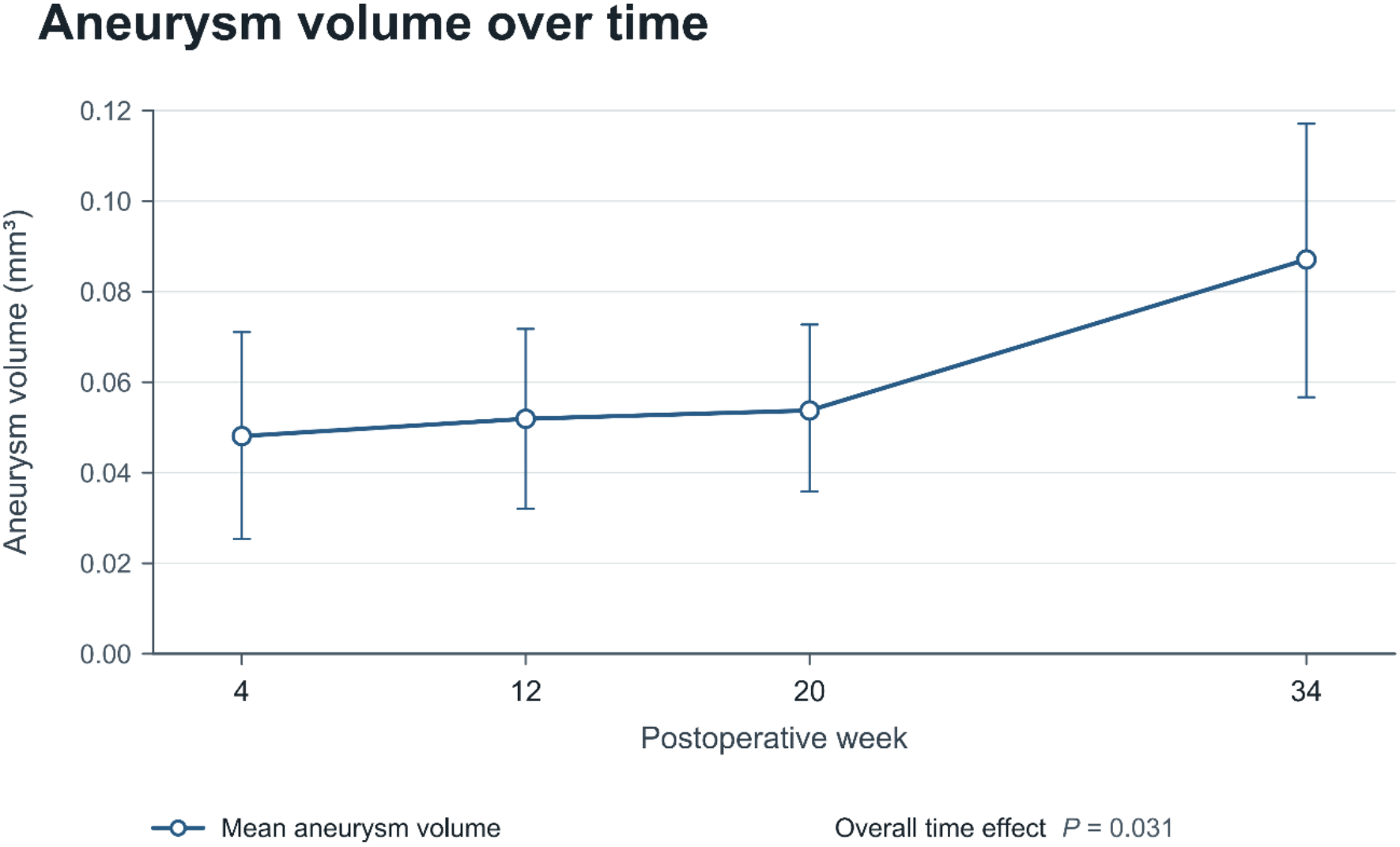
Aneurysm volume on serial MRA. Mean aneurysm volume at weeks 4, 12, 20, and 34. The overall P value for the time effect was 0.031.

### 3.4. Mortality

Of the 33 rats that survived beyond week 4, 11 (33.3%) died during subsequent follow-up through week 34 (Supplementary Table 4). The presumed causes of death were intracranial hemorrhage (n = 3), cerebral infarction (n = 2), and non-neurological causes (n = 6) (Supplementary Table 7). The largest number of deaths occurred between weeks 12 and 20 after surgery (n = 6; 54.5% of all deaths) (Supplementary Table 8).

## 4. Discussion

In this preliminary study, we applied several previously described methods of inducing cerebral aneurysms in rats and used serial 7-T MRA to visualize aneurysm development and changes in cerebral arterial morphology. MRA-detectable aneurysms were identified in approximately one-third of the surviving animals in the aneurysm-induction groups. The findings demonstrate the feasibility of longitudinally visualizing and measuring aneurysm morphology and cerebral arterial dimensions using an animal-bore MRI system.

Previous studies have reported enlargement of anterior-circulation arteries contralateral to CCA ligation and narrowing of arteries ipsilateral to ligation [25]. In our cohort, the contralateral post-OA ACA enlarged, while the MCA narrowed on both sides. Most aneurysms were visible by week 12 on retrospective review. Strange et al. reported a mean interval to aneurysm formation of 2.28 months in rat models using CCA and renal artery ligation [11]. The increase in mean aneurysm dimensions over time is also consistent with observations from an electron-microscopy study [26].

Previous studies have reported aneurysm induction rates ranging from 5% to 100%, with many studies reporting rates above 40% [9]. In the present study, the animal-level incidence of MRA-detectable aneurysms was 38.7% (12/31). This estimate may be lower than rates reported in studies using histological examination or electron microscopy because those methods can detect small lesions that may be below the spatial resolution of MRA.

Most aneurysms detected in our study were located in the right ACA, particularly in the right post-OA bifurcation segment. This distribution differs from that reported in several previous studies, in which aneurysms were frequently identified near the OA bifurcation of the ACA using histological examination or electron microscopy [5, 7, 17]. We did not identify aneurysms at this location on MRA. One possible explanation is that lesions near the OA bifurcation were too small to be detected. Histopathological or corrosion-cast correlation would be required to determine whether such small lesions were present.

Among the 33 rats that survived beyond week 4, 11 died during follow-up through week 34 (33.3%). The small group sizes and differences among induction protocols limited comparisons of mortality across groups.

Mean arterial diameters differed across induction groups in two segments of the left ACA. The small groups and differences in both diet and intervention limit attribution of these findings to an individual component of the induction protocols.

Previous studies have used repeated MRI to assess vascular changes in animal models, but some focused on the aorta or CCA rather than the cerebral arteries. Other studies attempted to image rat cerebral aneurysms but did not perform longitudinal examinations. Serial MRI has also been reported in a mouse aneurysm model, although that study used 3-T MRI and followed the animals for only 14 days [27]. The present study demonstrates the feasibility of serial high-field MRA for observing MRA-detectable cerebral aneurysms in rats over a substantially longer period.

This study has several limitations. First, we did not perform histopathological correlation of the arterial changes or aneurysms. Because the assessment relied on MRA, the validity of very small or equivocal lesions remains uncertain. Small outpouchings could qualify for inclusion on the basis of interval enlargement, which may have favored growing lesions in the size analysis. Second, we used three different aneurysm-induction protocols, which produced heterogeneous outcomes and limited the ability to compare the methods or generalize the findings. In particular, although group 3 had the highest observed animal-level aneurysm incidence (54.5%, 6/11), the 4-week MRA examination was performed before elastase injection; therefore, aneurysms already visible at that time cannot be attributed to elastase. Third, the causes of death were not established in all animals. MRA was insufficient to determine the exact cause of death, and aneurysm rupture or subarachnoid hemorrhage could not always be confirmed, even when suspected. Fourth, blood pressure and body weight were not measured systematically, limiting assessment of hypertension induction and nutritional status. Fifth, the reliability of 3D VR measurements was not independently validated. Finally, the optimal interval for serial imaging was not established, and no 8-week examination was performed, despite the observation that most aneurysms were visible on MRA by week 12.

This preliminary study examined the feasibility of longitudinal imaging in a rat CA model. The findings and practical experience gained from this work can inform future studies with more standardized protocols, larger sample sizes, and prespecified imaging schedules. Future work should also include pathological correlation of MRA findings, for example using corrosion casts and electron microscopy, to assess the sensitivity of MRA for detecting small aneurysmal lesions.

## 5. Conclusion

Serial 7-T TOF MRA enabled longitudinal visualization of MRA-detectable cerebral aneurysms and cerebral arterial changes in rats subjected to different aneurysm-induction protocols. The method may be useful for monitoring aneurysm development in vivo, although pathological validation is needed to establish its sensitivity for small lesions.

## Data availability

The data supporting the findings of this study are provided in the article and its supplementary materials. Further inquiries may be directed to the corresponding author.

## Ethics approval

All animal procedures were conducted in accordance with a protocol approved by the Institutional Animal Care and Use Committee of the Asan Institute for Life Sciences, Asan Medical Center, Seoul, Republic of Korea (approval no. 2022-14-174).

## Author contributions

DHL conceived and designed the study, supervised the project, and contributed to the original draft and critical revision. KL organized the data, performed the statistical analyses, and contributed to drafting and revision. MAD contributed to study design, establishment of the animal models, and manuscript revision. SH contributed to study design, establishment and management of the animal models, and manuscript revision. JTY provided statistical support and contributed to manuscript revision. MK, YK, BK, and YS reviewed and revised the manuscript.

---

**Supplementary Figure 1.**
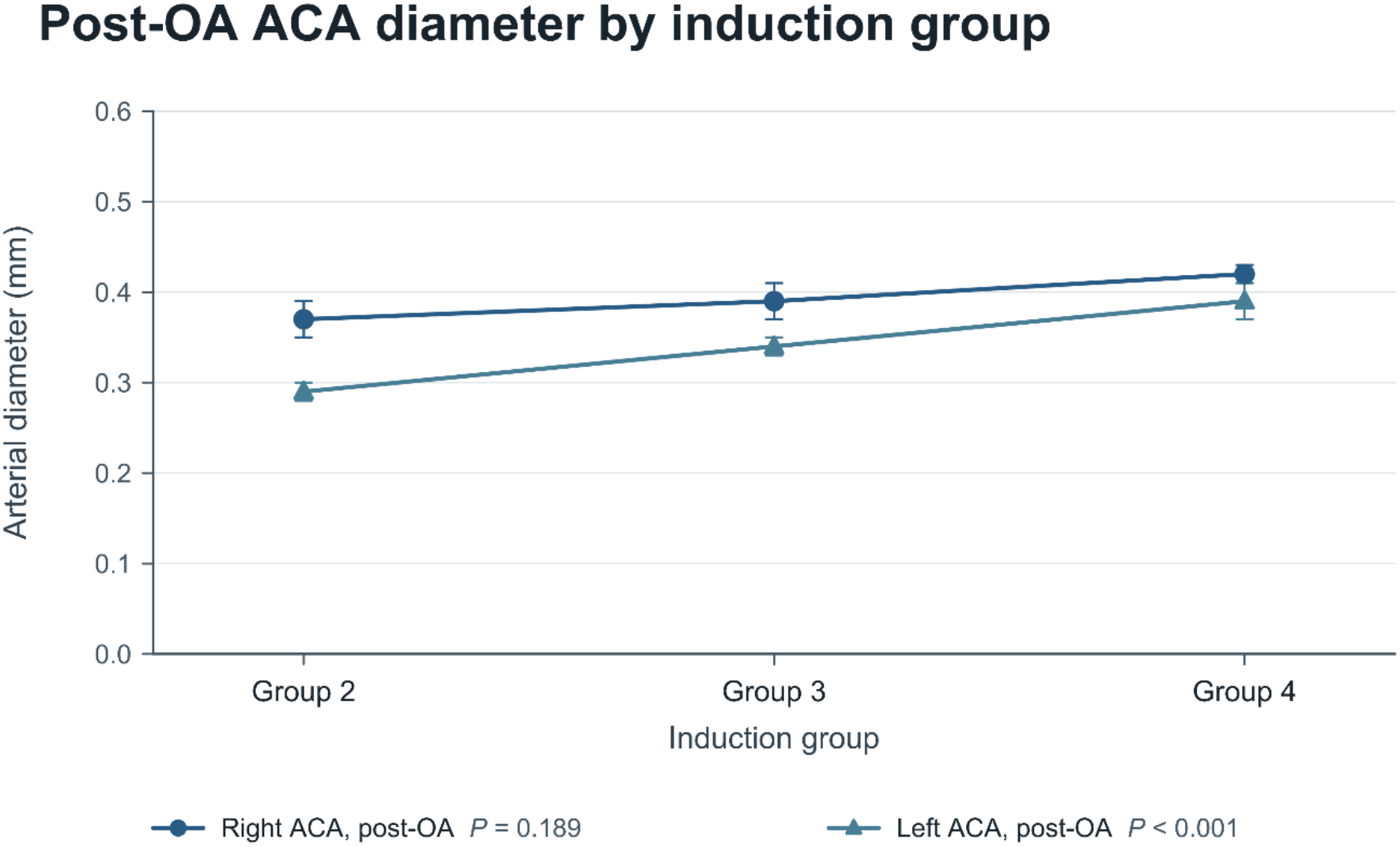
Post-OA ACA diameter by induction group. Mean diameters of the right and left ACA distal to the OA origin across examinations from week 4 through week 34. Overall between-group P values were 0.189 on the right and < 0.001 on the left (Supplementary Table 3).

**Supplementary Figure 2.**
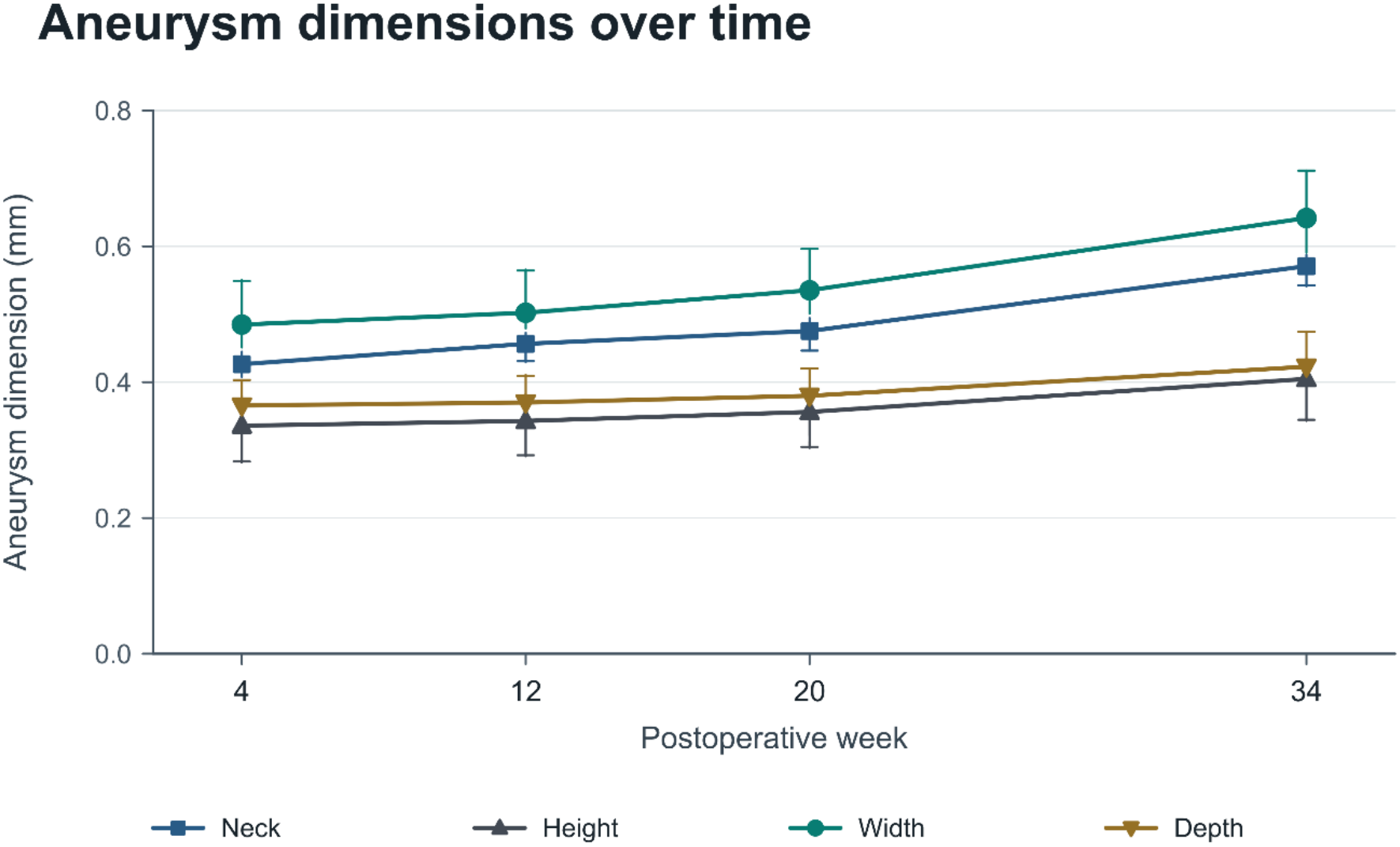
Aneurysm dimensions on serial MRA. Mean neck width, height, width, and depth of the aneurysms measured at each examination from week 4 through week 34.

**Supplementary Table 1.** Cerebral arterial diameters over time across all four groups.

|  | **Arterial diameter (mm)** |  |  |  | **P value** |  |  |  |
| **Artery** | **W4** | **W12** | **W20** | **W34** | **Overall** | **W4 vs W12** | **W4 vs W20** | **W4 vs W34** |
|---|---|---|---|---|---|---|---|---|
| Left ACA, pre-OA | 0.39 ± 0.02 | 0.34 ± 0.02 | 0.33 ± 0.02 | 0.37 ± 0.02 | 0.056 | 0.037 | 0.011 | 0.352 |
| Right ACA, post-OA | 0.36 ± 0.02 | 0.39 ± 0.02 | 0.41 ± 0.02 | 0.44 ± 0.03 | 0.042 | 0.374 | 0.085 | 0.011 |
| Left ACA, post-OA | 0.35 ± 0.02 | 0.34 ± 0.02 | 0.34 ± 0.02 | 0.36 ± 0.02 | 0.863 | 0.934 | 0.714 | 0.591 |
| Left OA | 0.33 ± 0.02 | 0.33 ± 0.02 | 0.35 ± 0.02 | 0.33 ± 0.02 | 0.909 | 0.892 | 0.404 | 0.841 |
| Right MCA | 0.36 ± 0.02 | 0.30 ± 0.02 | 0.30 ± 0.02 | 0.29 ± 0.02 | 0.002 | 0.002 | 0.003 | 0.003 |
| Left MCA | 0.35 ± 0.01 | 0.30 ± 0.01 | 0.28 ± 0.02 | 0.28 ± 0.02 | <0.001 | 0.002 | <0.001 | <0.001 |

Diameters are given as mean ± SD. Results are pooled across groups for vessels without a significant time-by-group interaction. W denotes weeks after surgery. ACA, anterior cerebral artery. MCA, middle cerebral artery. OA, olfactory artery.

**Supplementary Table 2.** Cerebral arterial diameters over time in group 2.

|  | **Arterial diameter (mm)** |  |  |  | **P value** |  |  |  |
| **Artery** | **W4** | **W12** | **W20** | **W34** | **Overall** | **W4 vs W12** | **W4 vs W20** | **W4 vs W34** |
|---|---|---|---|---|---|---|---|---|
| Right ICA | 0.65 ± 0.02 | 0.73 ± 0.03 | 0.77 ± 0.03 | 0.74 ± 0.03 | 0.003 | 0.006 | <0.001 | 0.014 |
| Left ICA | 0.52 ± 0.03 | 0.62 ± 0.03 | 0.60 ± 0.03 | 0.49 ± 0.04 | 0.003 | <0.001 | 0.017 | 0.417 |
| Right ACA, pre-OA | 0.35 ± 0.03 | 0.43 ± 0.03 | 0.48 ± 0.03 | 0.52 ± 0.04 | 0.002 | 0.022 | 0.002 | <0.001 |
| Right OA | 0.33 ± 0.02 | 0.37 ± 0.02 | 0.37 ± 0.02 | 0.40 ± 0.03 | 0.127 | 0.093 | 0.160 | 0.041 |
| BA | 0.46 ± 0.02 | 0.57 ± 0.02 | 0.59 ± 0.02 | 0.59 ± 0.02 | <0.001 | <0.001 | <0.001 | <0.001 |

Diameters are given as mean ± SD. Group 2 results are shown for vessels with a significant time-by-group interaction. W denotes weeks after surgery. ACA, anterior cerebral artery. BA, basilar artery. ICA, internal carotid artery. OA, olfactory artery.

**Supplementary Table 3.** Cerebral arterial diameters by induction group, weeks 4–34.

|  | **Arterial diameter (mm)** |  |  | **P value** |  |  |
| **Artery** | **Group 2** | **Group 3** | **Group 4** | **Overall** | **2 vs 3** | **2 vs 4** |
|---|---|---|---|---|---|---|
| Left ACA, pre-OA | 0.33 ± 0.01 | 0.31 ± 0.02 | 0.40 ± 0.02 | 0.023 | 0.363 | 0.031 |
| Right ACA, post-OA | 0.37 ± 0.02 | 0.39 ± 0.02 | 0.42 ± 0.01 | 0.189 | 0.202 | 0.077 |
| Left ACA, post-OA | 0.29 ± 0.01 | 0.34 ± 0.01 | 0.39 ± 0.02 | <0.001 | 0.017 | <0.001 |
| Left OA | 0.32 ± 0.01 | 0.32 ± 0.02 | 0.38 ± 0.02 | 0.085 | 0.775 | 0.027 |
| Right MCA | 0.31 ± 0.01 | 0.30 ± 0.01 | 0.31 ± 0.01 | 0.992 | 0.946 | 0.943 |
| Left MCA | 0.30 ± 0.01 | 0.28 ± 0.02 | 0.32 ± 0.01 | 0.363 | 0.445 | 0.411 |

Diameters are given as mean ± SD. Group comparisons include measurements from weeks 4, 12, 20, and 34. ACA, anterior cerebral artery. MCA, middle cerebral artery. OA, olfactory artery.

**Supplementary Table 4.** Aneurysms and deaths among rats surviving beyond week 4.

| **Outcome** | **Group 1<br>(n = 2)** | **Group 2<br>(n = 13)** | **Group 3<br>(n = 11)** | **Group 4<br>(n = 7)** | **Total<br>(n = 33)** |
|---|---|---|---|---|---|
| Rats with ≥1 aneurysm | 0 | 4 | 6 | 2 | 12 |
| Aneurysms | 0 | 5 | 7 | 3 | 15 |
| Rats that died during follow-up | 0 | 4 | 4 | 3 | 11 |

Column headings give the number of rats surviving beyond week 4. Group 1 was the sham group. Of the 31 rats in groups 2–4, 12 had at least one aneurysm (38.7%).

**Supplementary Table 5.** Anatomic sites of MRA-detected aneurysms.

| **Site** | **Group 2<br>(n = 5)** | **Group 3<br>(n = 7)** | **Group 4<br>(n = 3)** | **Total<br>(n = 15)** |
|---|---|---|---|---|
| Right ACA, post-OA | 4 | 4 | 2 | 10 |
| Left distal ACA | 0 | 2 | 0 | 2 |
| Right ICA | 0 | 1 | 0 | 1 |
| Left PCA, P1 segment | 1 | 0 | 1 | 2 |

Counts refer to individual aneurysms. ACA, anterior cerebral artery. ICA, internal carotid artery. MRA, magnetic resonance angiography. OA, olfactory artery. PCA, posterior cerebral artery.

**Supplementary Table 6.** Earliest MRA time point at which each aneurysm was visible on retrospective review.

| **Week first visible on MRA** | **Group 2<br>(n = 5)** | **Group 3<br>(n = 7)** | **Group 4<br>(n = 3)** | **Total<br>(n = 15)** |
|---|---|---|---|---|
| W4 | 1 | 6 | 1 | 8 |
| W12 | 2 | 1 | 2 | 5 |
| W20 | 1 | 0 | 0 | 1 |
| W34 | 1 | 0 | 0 | 1 |

W denotes weeks after surgery. In group 3, six lesions were retrospectively visible on the week 4 MRA obtained before elastase injection. The seventh was first visible at week 12. MRA, magnetic resonance angiography.

**Supplementary Table 7.** Presumed causes of death after week 4.

| **Presumed cause** | **Group 1<br>(n = 0)** | **Group 2<br>(n = 4)** | **Group 3<br>(n = 4)** | **Group 4<br>(n = 3)** | **Total<br>(n = 11)** |
|---|---|---|---|---|---|
| Intracranial hemorrhage | 0 | 2 | 1 | 0 | 3 |
| Cerebral infarction | 0 | 0 | 0 | 2 | 2 |
| Non-neurological cause | 0 | 2 | 3 | 1 | 6 |

Column headings give the number of deaths after week 4 and through week 34.

**Supplementary Table 8.** Timing of deaths after week 4.

| **Postoperative interval** | **Group 1<br>(n = 0)** | **Group 2<br>(n = 4)** | **Group 3<br>(n = 4)** | **Group 4<br>(n = 3)** | **Total<br>(n = 11)** |
|---|---|---|---|---|---|
| After W4 through W12 | 0 | 3 | 1 | 0 | 4 |
| After W12 through W20 | 0 | 1 | 2 | 3 | 6 |
| After W20 through W34 | 0 | 0 | 1 | 0 | 1 |

W denotes weeks after surgery. Column headings give the number of deaths after week 4 and through week 34.

## References

1. Liu, Z., et al., Potential Therapeutic Strategies for Intracranial Aneurysms Targeting Aneurysm Pathogenesis. Front Neurosci, 2019. 13: p. 1238.

2. Lee, S., et al., Deficiency of endothelium-specific transcription factor Sox17 induces intracranial aneurysm. Circulation, 2015. 131(11): p. 995–1005.

3. Hayashi, K. and E. Shimizu, Composition of connective tissues and morphometry of vascular smooth muscle in arterial wall of DOCA-salt hypertensive rats - In relation with arterial remodeling. J Biomech, 2016. 49(7): p. 1225–1229.

4. Yokoi, T., et al., Suppression of cerebral aneurysm formation in rats by a tumor necrosis factor-α inhibitor. J Neurosurg, 2014. 120(5): p. 1193–200.

5. Abekura, Y., et al., Eicosapentaenoic acid prevents the progression of intracranial aneurysms in rats. J Neuroinflammation, 2020. 17(1): p. 129.

6. Yokosuka, K., et al., Roles of Phytoestrogen in the Pathophysiology of Intracranial Aneurysm. Stroke, 2021. 52(8): p. 2661–2670.

7. Miyata, T., et al., Osteoprotegerin Prevents Intracranial Aneurysm Progression by Promoting Collagen Biosynthesis and Vascular Smooth Muscle Cell Proliferation. J Am Heart Assoc, 2020. 9(17): p. e015731.

8. Hashimoto, N., H. Handa, and F. Hazama, Experimentally induced cerebral aneurysms in rats. Surg Neurol, 1978. 10(1): p. 3–8.

9. Aoki, T., et al., Rat Model of Intracranial Aneurysm: Variations, Usefulness, and Limitations of the Hashimoto Model. Acta Neurochir Suppl, 2020. 127: p. 35–41.

10. Oka, M., et al., The Bilateral Ovariectomy in a Female Animal Exacerbates the Pathogenesis of an Intracranial Aneurysm. Brain Sci, 2020. 10(6).

11. Strange, F., et al., Preclinical Intracranial Aneurysm Models: A Systematic Review. Brain Sci, 2020. 10(3).

12. Lerman, L.O., et al., Animal Models of Hypertension: A Scientific Statement From the American Heart Association. Hypertension, 2019. 73(6): p. e87–e120.

13. Eldawoody, H., et al., Simplified experimental cerebral aneurysm model in rats: comprehensive evaluation of induced aneurysms and arterial changes in the circle of Willis. Brain Res, 2009. 1300: p. 159–68.

14. Okada, A., et al., Identification of The Unique Subtype of Macrophages in Aneurysm Lesions at the Growth Phase. J Stroke Cerebrovasc Dis, 2022. 31(12): p. 106848.

15. Shimizu, K., et al., Hemodynamic Force as a Potential Regulator of Inflammation-Mediated Focal Growth of Saccular Aneurysms in a Rat Model. J Neuropathol Exp Neurol, 2021. 80(1): p. 79–88.

16. Kushamae, M., et al., Involvement of neutrophils in machineries underlying the rupture of intracranial aneurysms in rats. Scientific Reports, 2020. 10(1): p. 1–12.

17. Jamous, M.A., et al., Role of estrogen deficiency in the formation and progression of cerebral aneurysms. Part I: experimental study of the effect of oophorectomy in rats. Journal of neurosurgery, 2005. 103(6): p. 1046–1051.

18. Shi, Y., et al., Nrf-2 signaling inhibits intracranial aneurysm formation and progression by modulating vascular smooth muscle cell phenotype and function. J Neuroinflammation, 2019. 16(1): p. 185.

19. Lampmann, T., et al., Experimental Induction of Intracranial Aneurysms in Rats: A New Model Utilizing a Genetic Modification within the EDNRA Gene. Brain Sci, 2022. 12(9).

20. Tutino, V.M., et al., Endogenous animal models of intracranial aneurysm development: a review. Neurosurg Rev, 2021. 44(5): p. 2545–2570.

21. Cayron, A.F., et al., Imaging of intracranial aneurysms in animals: a systematic review of modalities. Neurosurg Rev, 2023. 46(1): p. 56.

22. Langheinrich, A.C., et al., Evaluation of the middle cerebral artery occlusion techniques in the rat by in-vitro 3- dimensional micro- and nano computed tomography. BMC Neurol, 2010. 10: p. 36.

23. Wang, J., et al., Rapamycin Increases Collateral Circulation in Rodent Brain after Focal Ischemia as detected by Multiple Modality Dynamic Imaging. Theranostics, 2019. 9(17): p. 4923–4934.

24. Kang, M., et al., MRI visualization of whole brain macro-and microvascular remodeling in a rat model of ischemic stroke: a pilot study. Scientific reports, 2020. 10(1): p. 4989.

25. Struys, T., et al., In vivo evidence for long-term vascular remodeling resulting from chronic cerebral hypoperfusion in mice. Journal of Cerebral Blood Flow & Metabolism, 2017. 37(2): p. 726–739.

26. Schwyzer, L., et al., Scanning electron microscopy analysis of incidence and growth pattern of experimentally induced intracranial aneurysms in rat model. Brain Hemorrhages, 2021. 2(1): p. 1–5.

27. Makino, H., et al., Successful serial imaging of the mouse cerebral arteries using conventional 3-T magnetic resonance imaging. J Cereb Blood Flow Metab, 2015. 35(9): p. 1523–7.

